# Ensemble modeling and conservation prioritization of *Rosa chinensis* var*. spontanea* under climate change

**DOI:** 10.64898/2026.12.03.771244

**Authors:** Zhen Xing, Lusheng Wan, Xinyue Chang, Xueda Chen, Fang Wang, Zixuan Chen, Lijiao Ai

## Abstract

*Rosa chinensis* var. *spontanea* is an important wild progenitor of modern roses. It has been assessed as Endangered (EN) on the IUCN Red List and is listed as a Class II National Key Protected Wild Plant in China. Most previous studies on the potential distributions of *Rosa* species have relied on MaxEnt. These studies have rarely examined model uncertainty, climate refugia, extinction risk, or conservation gaps. In this study, we used ensemble models to project changes in suitable habitat under future climate scenarios. Among the ensemble models, the committee–averaging ensemble (EMca) showed the best overall performance (AUC = 0.997; TSS = 0.946; Kappa = 0.894; Boyce index = 0.887). Under current climate conditions, the potential suitable habitat covers approximately 427,200 km². Suitable habitat is projected to expand under future climate conditions, and the centroid of suitable habitat is projected to shift toward the northeast. Core refugia are concentrated along the margin of the Sichuan Basin and in the transitional zone of the Yunnan–Guizhou Plateau. We developed a multi–criteria scoring framework based on 11 indicators to prioritize conservation areas. The top 5% highest–priority areas contained 97.33% of the core refugia, and this prioritization was robust to ±20% perturbation of indicator weights, with spatial overlap exceeding 99.46%. Nevertheless, existing national nature reserves cover only 3.38% (8,339 km²) of these core refugia, indicating a significant conservation gap.

## 1. Introduction

*Rosa chinensis* var. *spontanea* (Rehder & E.H.Wilson) T.T.Yu & T.C.Ku is a wild rose endemic to southwestern China. It is an important wild ancestor of modern roses and a valuable germplasm resource for rose breeding. It has high ornamental and medicinal value. The variety is assessed as Endangered (EN) in the China Biodiversity Red List– Higher Plants (2020) and is designated as a Class II National Key Protected Wild Plant in China [1]. Its wild populations are threatened by over–exploitation, climate change, and habitat degradation [1]. Studies on its in situ and ex situ conservation, artificial propagation, and germplasm storage remain scarce. Extinction of the remaining populations would result in the irreversible loss of irreplaceable genetic resources. Identifying climate refugia and delineating conservation priority areas by coupling distributional predictions with future climate scenarios is therefore essential.

Studies on the potential geographic distributions of *Rosa* species have relied mainly on single–algorithm models such as the maximum entropy model (MaxEnt) [2–4]. Li et al. [5] investigated the *R. chinensis* var. *spontanea*–*R. lucidissima* complex and identified precipitation as an important factor in niche differentiation. Historical climatic fluctuations likely drove migration and shifts in distribution patterns in this complex [5]. However, that study relied mainly on MaxEnt and did not involve ensemble modeling or systematic conservation planning. Existing studies have mainly focused on spatiotemporal changes in suitable habitat, whereas integrated assessments of climate refugia, habitat loss risk, and conservation gaps remain limited. For *R. chinensis* var*. spontanea*, suitable habitat predictions alone cannot support long-term conservation decisions or the development of sound conservation plans and management measures.

Biomod2 is an ensemble species distribution modeling platform that has been widely used to predict the distributions of invasive, medicinal, and endangered species [6, 7]. Compared with single models, ensemble modeling can reduce the limitations of individual models that show low stability and substantial bias. Multivariate Environmental Similarity Surface (MESS) analysis identifies areas with novel climatic conditions and assesses uncertainty associated with model extrapolation [8]. Climate refugia identification, multi-criteria conservation prioritization, and conservation gap analysis can be integrated into a comprehensive framework that links species distribution predictions to conservation planning [9].

This study aims to predict the spatial distribution of *R. chinensis* var. *spontanea* under different climate scenarios and periods. We analyze distributional changes and their main drivers, identify climate refugia, assess habitat loss risk and extrapolation uncertainty, develop a multi-criteria conservation prioritization framework, and quantify conservation gaps. This study establishes an integrated framework that combines ensemble modeling, refugia identification, risk assessment, delineation of conservation priority areas, and conservation gap analysis. This work may provide scientific guidance for conserving wild germplasm resources of *R. chinensis* var*. spontanea*.

## 2. Material and methods

### 2.1. Presence records of *R. chinensis* var. *spontanea*

The distribution data of *R. chinensis* var. *spontanea* were obtained from the Global Biodiversity Information Facility (GBIF; https://www.gbif.org/; occurrence download: https://doi.org/10.15468/dl.2umpqx, downloaded on 7 October 2026) and the Chinese Virtual Herbarium (CVH; https://www.cvh.ac.cn/; accessed on 10 August 2026). In order to make the sample data more representative of the current period, this study only selected the sample data after 1970. Data cleaning: (i) records of cultivated individuals were removed; (ii) Records with uncertain or missing coordinates were removed. To reduce spatial autocorrelation and overfitting, occurrence records were thinned with ENMtools v1.3, retaining one record per 2.5 arc-minute grid cell [10]. Finally, 65 valid occurrence records within China were obtained for model construction.

The map of China was obtained from the National Mapping Geographic Information Bureau Standard Map Service website (http://bzdt.ch.mnr.gov.cn/index.html), using the China map with review number GS (2019) 1822 (http://bzdt.ch.mnr.gov.cn/), which was converted to shapefile (shp) format for subsequent analysis and mapping.

### 2.2 Environmental variables

Environmental variables included climate, topography, land cover, human activity, and soil properties. Current climate data (1970–2000) and solar radiation data were obtained from the WorldClim v2.1 [11]. Topographic variables (slope, aspect, and elevation) were obtained from the EarthEnv Database [12]. Land cover (gm_lc) was obtained from the Global Land Cover by National Mapping Organizations (GLCNMO) dataset (Version 3). It was included in the model as a categorical variable [13]. Human footprint data were obtained from the Global Human Footprint Dataset (Geographic) [14]. Soil data were obtained from the HWSD v1.2 Database [15]. Future climate data were obtained from WorldClim v2.1 [11]. Predictions used the BCC-CSM2-MR climate model. Four shared socioeconomic pathways (SSP126, SSP245, SSP370, and SSP585) and four periods (2021–2040, 2041–2060, 2061–2080, and 2081–2100) were considered. All variables were resampled to a 2.5 arc-minute resolution and masked to the study area.

To mitigate multicollinearity, we first calculated Pearson correlation coefficients for all variables. For variables with |r| > 0.7, one variable was retained based on its biological relevance to the distribution of the *R. chinensis* var. *spontanea*. Then, VIF analysis was performed on the remaining variables, and variables with VIF > 10 were removed [16]. Finally, 10 variables were retained for model construction (Table 1).

**Table 1.** Environmental variables used for modeling the potential distribution of *R. chinensis* var. *spontanea*.

| **Variable** | **Description** | **Unit** |
|---|---|---|
| bio1 | Annual mean temperature | °C |
| bio9 | Mean temperature of driest quarter | °C |
| bio13 | Precipitation of wettest month | mm |
| bio19 | Precipitation of coldest quarter | mm |
| slope | Slope | ° |
| elev | Elevation | m |
| gm_lc | Land cover type |  |
| human_footprint | Human Footprint Index |  |
| t_oc | Topsoil organic carbon content | % |
| t_clay | Topsoil clay content | % |

### 2.3 Species distribution modeling

We fitted species distribution models using the biomod2 package (v4.3-4-6) in R (v4.3.3) [17]. Pseudo-absences were randomly selected within the study area (random strategy) with 1,000 pseudo-absences per repetition and 3 repetitions [18]. Nine algorithms were run for the single models: ’ANN’, ’CTA’, ’FDA’, ’GBM’, ’MARS’, ’ MaxEnt ’, ’MAXNET’, ’RF’, and ’RFd’. We used random cross-validation with 10 repetitions, using 85% of the data for training and 15% for testing. For MaxEnt, we used parameters optimized with kuenm: a regularization multiplier (RM) of 0.9 and a feature combination (FC) of LQP. The other algorithms used the bigboss presets in Biomod2 [17]. Model performance was evaluated using the area under the receiver operating characteristic curve (AUC), true skill statistic (TSS), Kappa, and Boyce index [17, 19].

Ensemble models were constructed using four methods in Biomod2: EMmean, EMmedian, EMca (committee averaging), and EMwmean [17]. Only single models with TSS ≥ 0.7 were included in the ensemble [20]. Based on performance across the evaluation metrics, the EMca ensemble was selected for subsequent analyzes.

### 2.4 Identification of climate refugia

First, continuous habitat suitability was converted to binary maps (suitable vs. unsuitable) using the threshold that maximized TSS [21, 22]. Then, climate refugia were identified by intersecting suitable areas across multiple periods [21–23]. In this study, we defined vulnerable habitats as areas that are currently suitable but unsuitable in all future periods; lenient refugia as areas that are currently suitable and remain suitable in at least 50% of future periods; strict refugia as areas that are suitable in all future periods, regardless of their current suitability; and core refugia as areas that are currently suitable and remain suitable in all future periods.

### 2.5 Assessment of habitat loss risk and vulnerability

Risk levels were assigned based on the retention rate of currently suitable areas in future periods (Table 2). The retention rate was defined for this study as the proportion of future periods in which currently suitable areas remained suitable, relative to the total number of future periods. This indicator uses currently suitable areas as the baseline and reflects their probability of remaining suitable under future scenarios. This classification drew on the basic rationale of current-future suitable area comparison and range change assessment [24]. The specific thresholds were set according to the conservation objectives of this study.

**Table 2.** Classification of habitat loss risk levels for *R. chinensis* var. *spontanea*.

| **Risk level** | **Class description** | **Criteria** |
|---|---|---|
| - | Always unsuitable | Unsuitable in current and all future periods |
| 1 | Very low risk (potential expansion) | Currently unsuitable but suitable in at least one future period |
| 2 | Low risk | Currently suitable, retention rate > 66% |
| 3 | Moderate risk | Currently suitable, 33% < retention rate ≤ 66% |
| 4 | High risk | Currently suitable, 0 < retention rate ≤ 33% |
| 5 | Very high risk | Currently suitable, retention rate = 0 |

Note: Retention rate = number of future periods (4 periods × 4 SSPs) in which a currently suitable pixel remains suitable / 16.

The Vulnerability Index (VI) refers to the species climate change vulnerability framework of Williams et al. [25]. It also uses the three IPCC vulnerability components—exposure, sensitivity, and adaptive capacity—to operationalize the index. This framework holds that vulnerability is jointly determined by exposure and sensitivity and is modulated by adaptive capacity. Exposure and sensitivity contribute positively to vulnerability, while adaptive capacity contributes negatively [26]. Adaptive capacity can be expressed as the ability of species to persist in situ, shift to more suitable local microhabitats, or migrate to more suitable areas [26]. In this study, the three components were operationalized as indirect proxy indicators. Exposure was proxied by the mean decline in climate suitability across future scenarios, relative to the current period.

Sensitivity was proxied by the standardized variance of suitability values within a 3 × 3 focal window. This proxy captures landscape-level sensitivity only and does not represent intrinsic species sensitivity. Adaptive capacity was represented only by migration accessibility, defined as A = 1/d, where d is the distance to core refugia in grid cells (d ≥ 1; if d = 0, A is set to 1). Shorter distances indicate higher accessibility. This measure does not cover in situ persistence, phenotypic plasticity, or other adaptive pathways. VI = (exposure × sensitivity) / (A + ε). ε = 0.01 is an empirical regularization term. It prevents numerical instability when A approaches 0 after standardization. Its dimension and value must match the standardization method of A. VI values above the 99th percentile were winsorized to that percentile, then min-max normalized to 0–1. Five relative levels were defined using thresholds of 0.2, 0.4, 0.6, and 0.8.

### 2.6 Multivariate environmental similarity surface (MESS) and most dissimilar variable (MoD) analyzes

MESS and MoD analyzes were used to evaluate the degree of current and future climate anomalies, as well as key factors influencing changes in potentially suitable habitats. The mess function in the dismo package was used to calculate MESS for each future period. MESS measures how similar projected environmental conditions are to the range of conditions in the training data. Negative values indicate that projected conditions fall outside the training range. These conditions are considered novel. At each pixel, the variable showing the greatest deviation was defined as the Most Dissimilar Variable (MoD) [20, 27, 28].

### 2.7 Systematic conservation planning

This study referred to the multi-criteria decision-making framework for systematic conservation planning [29, 30]. We built a weighted scoring system with 11 indicators. It covers five dimensions: climate change response, habitat quality and connectivity, habitat loss risk, climate refugia, and ecological value (Table 3). All criteria were min-max normalized before weighted summation, and the weights sum to 1.00. Weights were set according to the research objectives and tested through ±20% sensitivity analysis, with the results reported in Supporting information (S1 Table). The top 5% priority areas remained >99.46% consistent under this perturbation.

**Table 3.**
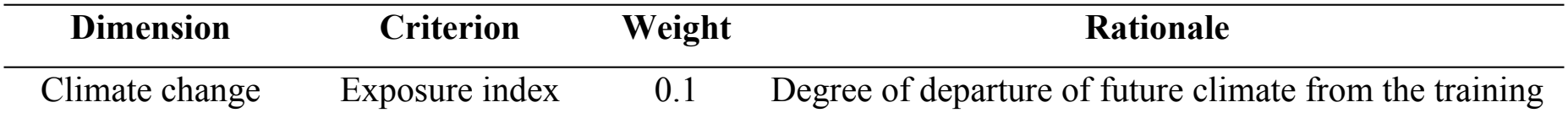
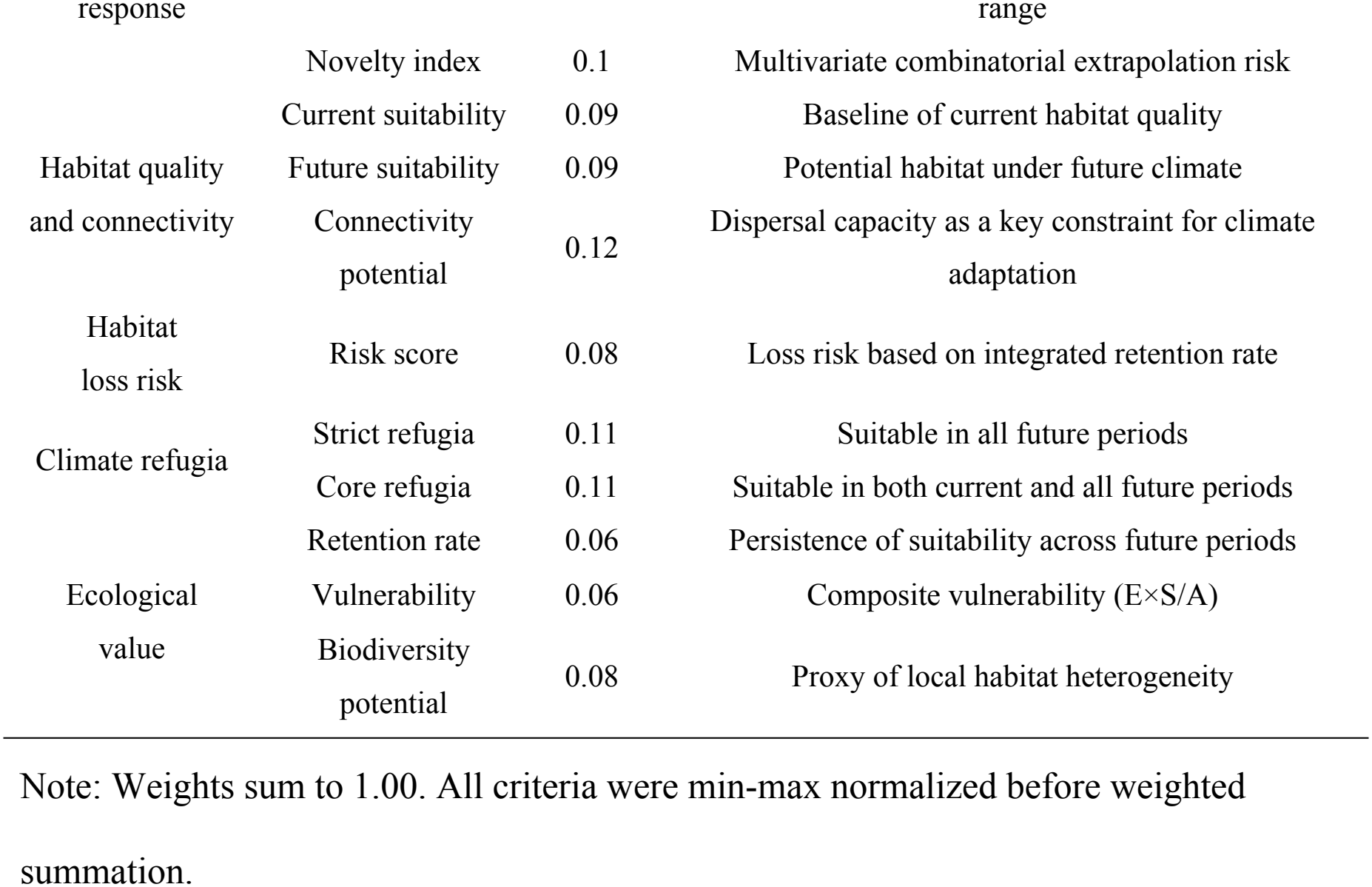
Criteria, dimensions and weights of the systematic conservation planning framework.

The composite conservation score was grouped into five priority levels (Levels 1–5) based on quintile thresholds. Levels 1–5 correspond to very low risk (potential expansion), general protection, important protection, priority protection, and core protection areas. Each level covers approximately 20% of the study area. To identify areas requiring the most urgent conservation attention and to define high-quality source areas for connectivity analysis, we a priori defined the top 5% of areas ranked by the composite conservation score as the most urgent core areas. This threshold provides a consistent basis for prioritizing conservation efforts and allows comparisons across scenarios.

### 2.8 Conservation gap analysis

Nature reserve boundaries were obtained from the Resource and Environment Science and Data Center, Institute of Geographic Sciences and Natural Resources Research, Chinese Academy of Sciences. The dataset includes 682 national nature reserves established in China as of 2023.

## 3. Results

### 3.1 Accuracy evaluation and selection of the best ensemble model

Among the single models, RF showed the highest AUC, TSS, and Kappa values, followed by GBM (Table 4). MAXNET showed intermediate AUC, TSS, and Kappa values, but had a relatively high Boyce index (0.955). Overall, the ensemble models performed better than most single models in terms of AUC and Kappa. Among the four ensemble algorithms, EMca showed the best overall performance, with AUC tied with EMmean for the highest value and the highest Kappa and Boyce index values. Its TSS was also close to the highest value, and EMca was therefore selected for subsequent analyzes.

**Table 4.**
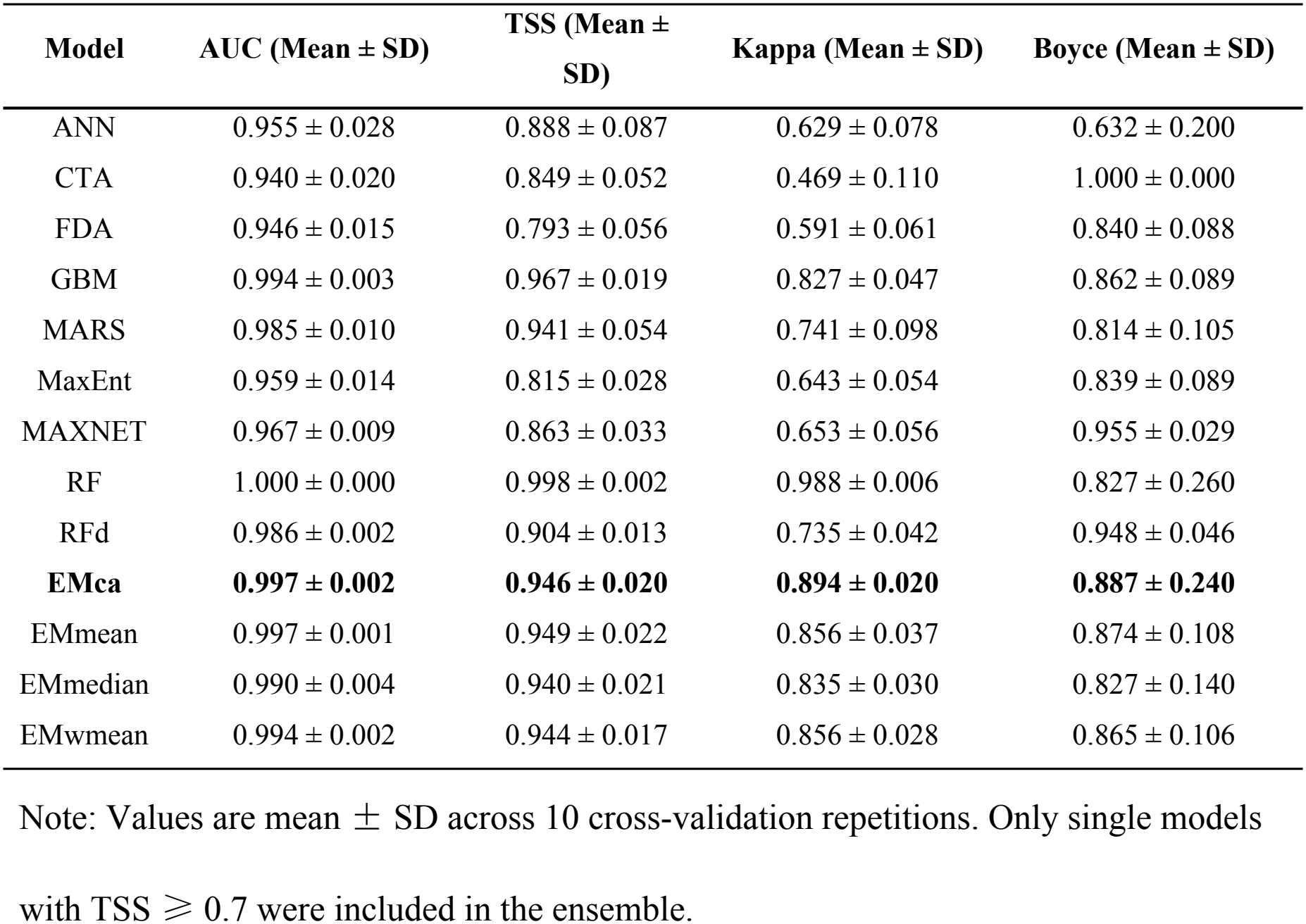
Performance metrics of single and ensemble models.

### 3.2 Current and future potential geographical distribution

Under current conditions, suitable habitat for *R. chinensis* var. *spontanea* was mainly distributed in Sichuan, Chongqing, Guizhou, eastern Yunnan, western Hubei, and southern Shaanxi (Fig 1A, 1B). Highly suitable habitat was mainly concentrated along the margins of the Sichuan Basin and in the hilly transition zone of the Yunnan-Guizhou Plateau.

**Fig 1.**
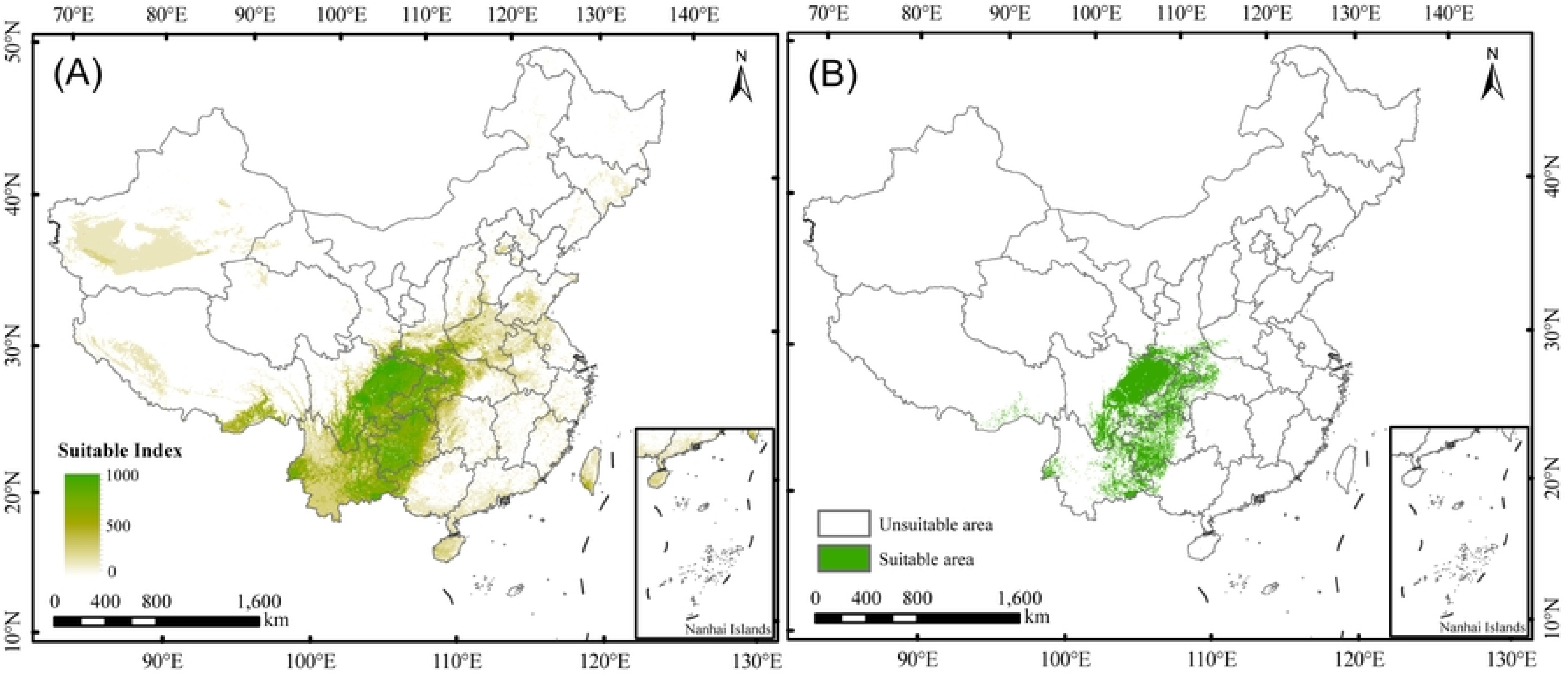
Potential distribution of *R. chinensis* var. *spontanea* under current climatic conditions. (A) Continuous suitability map (0–1000) generated by the EMca model; (B) binary suitability map based on the TSS threshold (TSSbin).

Future projections indicated an overall expansion of total suitable habitat. Under current conditions, suitable habitat covered 427,200 km² (4.45% of the study area). By 2081–2100, suitable habitat area was projected to increase to 614,226 km² (6.40% of the study area) under SSP126. The largest expansion was projected under SSP585, with suitable habitat reaching 794,619 km² (8.29% of the study area) (Fig 2A). Overall, habitat expansion increased with emissions scenario intensity.

**Fig 2.**
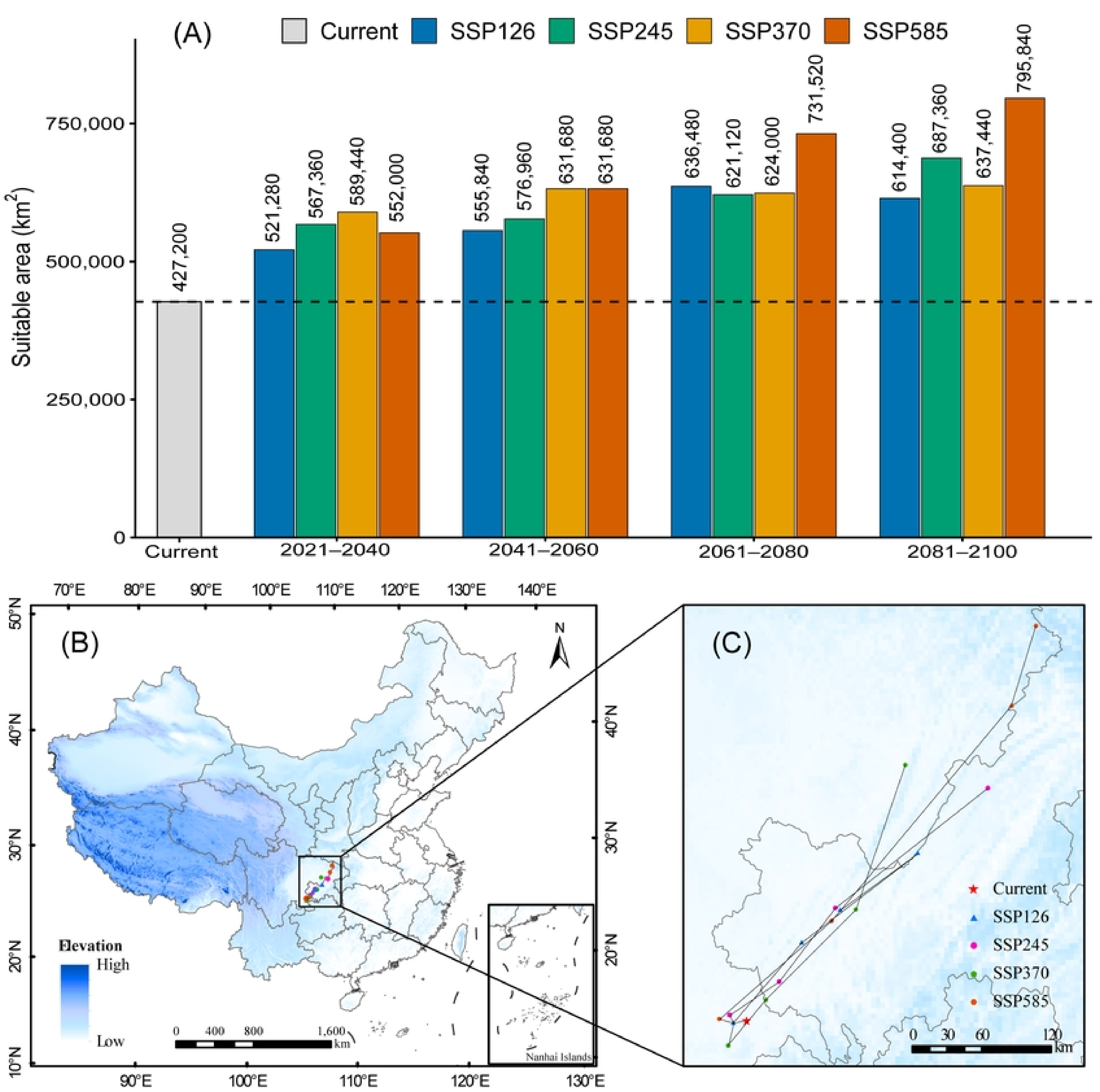
Changes in suitable habitat area and centroid migration of *R. chinensis* var. *spontanea* under future climate scenarios. (A) Changes in suitable habitat area across future periods and SSP scenarios. (B–C) Spatial shifts in the centroid of suitable habitat.

The centroid of suitable habitat shifted northeastward under future climate scenarios (Fig 2B–C). The current centroid was located at 105.59°E, 28.88°N. By 2081–2100, the centroid moved about 124 km northeastward under SSP126. Under SSP585, the migration distance reached about 420 km, and the centroid moved to 108.30°E, 31.87°N. Complete projected distribution maps for all 16 future periods are provided in the Supporting information (S1–S16 Figs).

### 3.3 Identification of climate refugia

The intersection of suitable habitat over consecutive periods identified three types of refugia (Fig 3). Strict refugia, defined as areas suitable over all future periods, covered 296,640 km² (69.44% of current suitable habitat). Lenient refugia, defined as areas suitable in at least 50% of future periods, covered 370,560 km² (86.74%). Core refugia, defined as areas currently suitable and suitable over all future periods, covered 246,720 km² (57.75%). All three types of refugia were mainly concentrated in the Sichuan Basin and adjoining areas of Chongqing, northern Guizhou, western Hubei, and southern Shaanxi.

**Fig 3.**
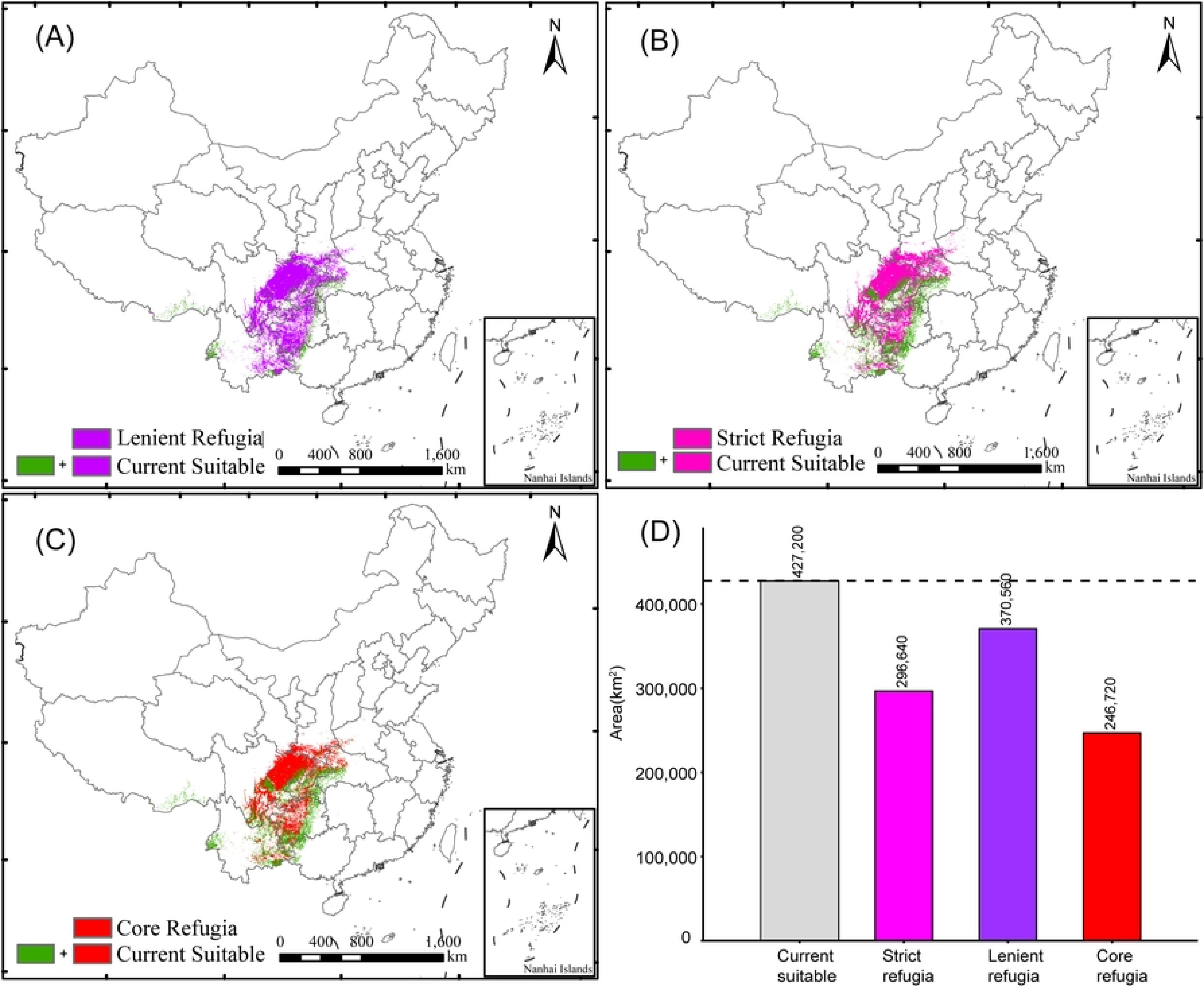
Identification and area of climate refugia for *R. chinensis* var. *spontanea*. (A) Lenient refugia (currently suitable and suitable in ≥50% of future periods); (B) Strict refugia (suitable in all future periods); (C) Core refugia (currently suitable and suitable in all future periods); (D) Area statistics of refugia types.

### 3.4 Assessment of habitat loss risk

The habitat loss risk map (Fig 4) shows that the areas covered by the very high-risk areas (12,766 km²) and the high-risk areas (31,138 km²) are relatively small, mainly distributed in scattered patches along the edges of the existing suitable habitats. These patches are mainly in the southern edge, and relatively fewer in the western and eastern edges. In contrast, the very low risk zone (736,576 km²) and the low-risk zone (346,622 km²) account for a large proportion. The very low-risk areas are mainly distributed along the edges of the suitable habitats and in the areas extending towards the northwest and northeast, while the low-risk areas are mainly concentrated in the central and southern regions.

**Fig 4.**
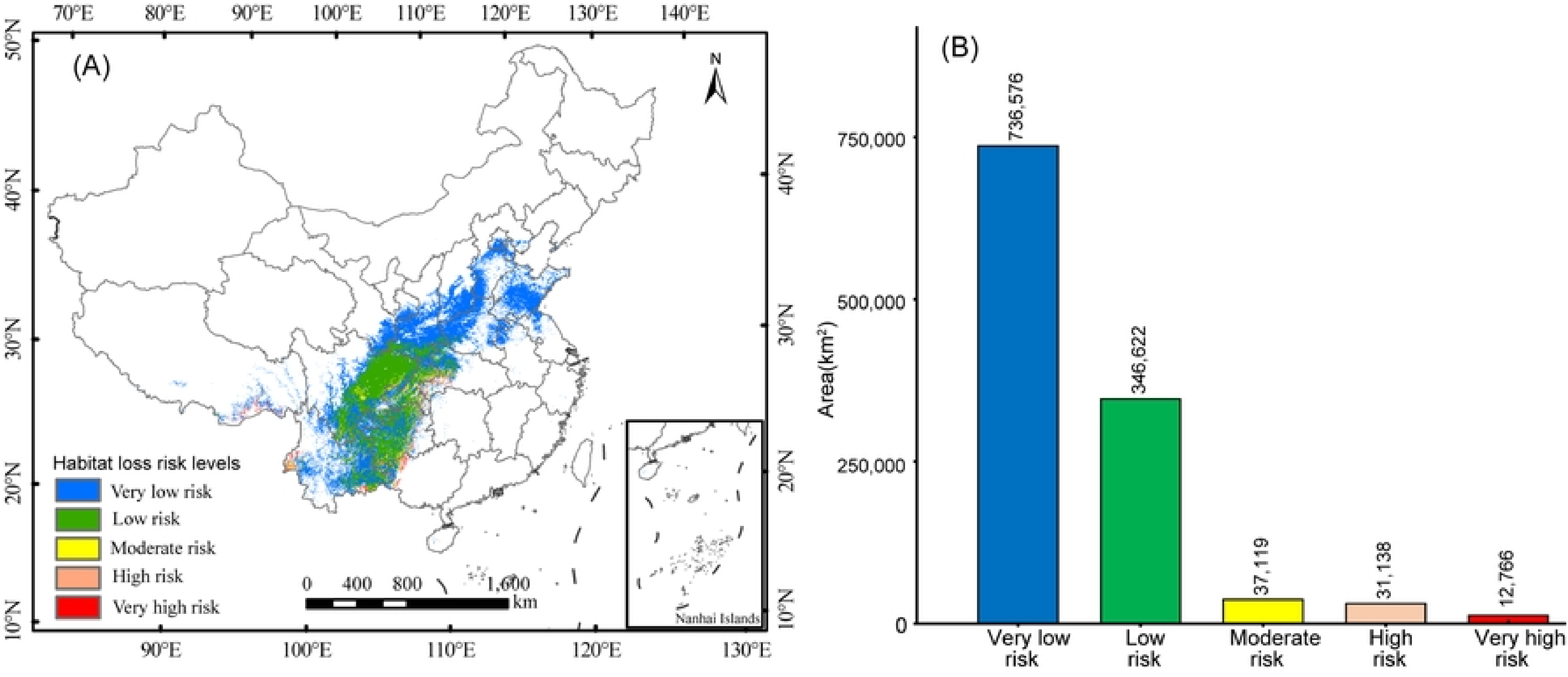
Habitat loss risk levels for *R. chinensis* var. *spontanea*. (A) Spatial distribution of five risk levels; (B) Area of each risk level.

Fig 5 shows the spatial distributions of habitat vulnerability and its three components. High exposure (Fig 5A) was mainly concentrated in the central and southern parts of the study area, with some patches extending northeastward. High sensitivity (Fig 5B) was mainly concentrated within the suitable habitat area, particularly in the southwestern and south-central regions. Adaptive capacity showed a spatial gradient (Fig 5C). Values were relatively high in much of the central and southern regions, but lower in parts of the northwestern and northeastern regions. The composite vulnerability index (Fig 5D) showed a patchy distribution, with high values mainly in the south-central suitable habitat. These high-vulnerability areas partly overlapped with areas of high exposure and high sensitivity. Overall, habitat vulnerability varied strongly within the suitable habitat. Future conservation efforts should therefore focus on monitoring population changes in high-vulnerability areas, particularly in the south-central region.

**Fig 5.**
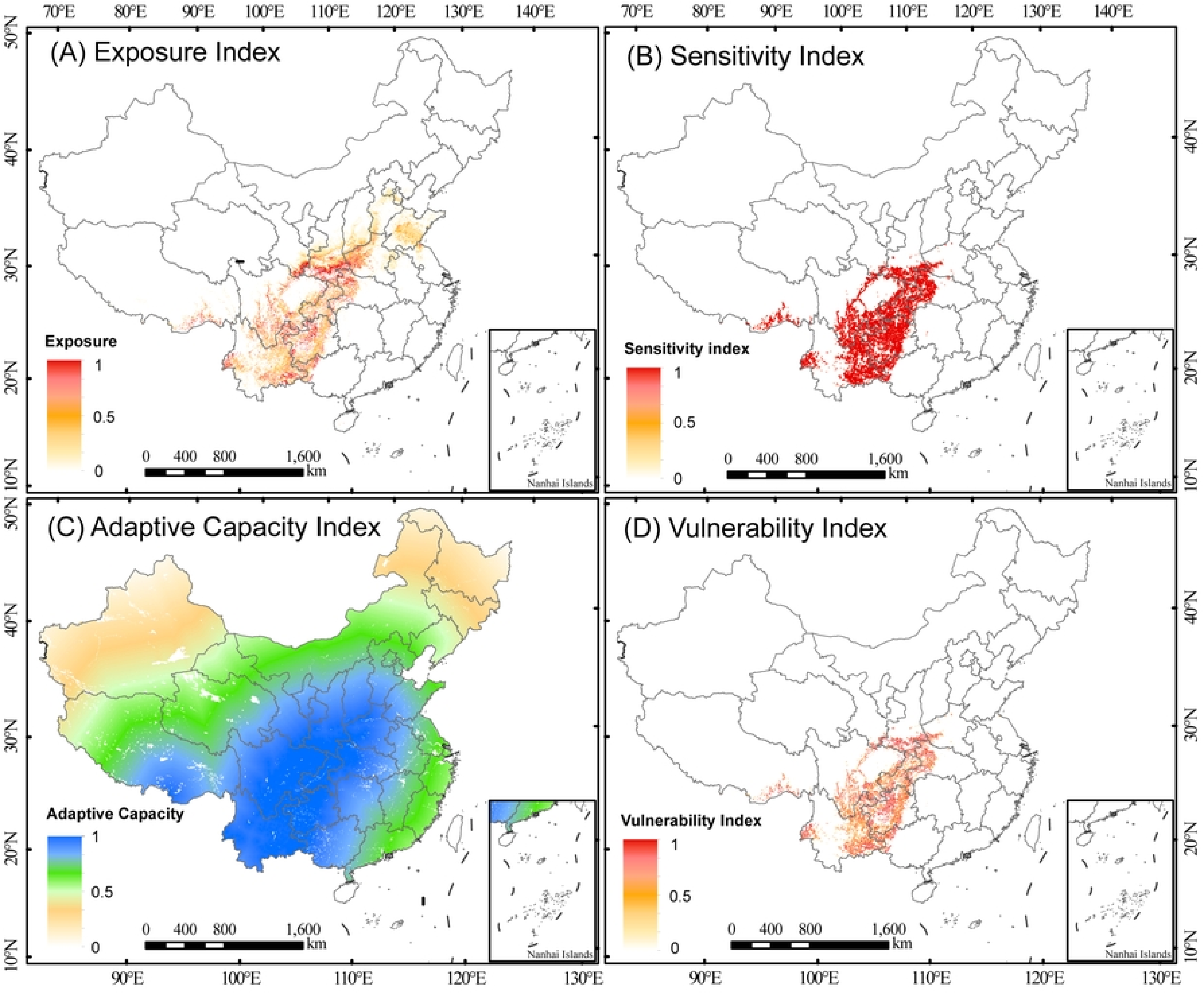
Habitat vulnerability index of *R. chinensis* var. *spontanea* and its components. (A) Exposure index; (B) sensitivity index; (C) adaptive capacity index; (D) composite vulnerability index.

### 3.5 Dominant environmental variables and extrapolation uncertainty in habitat change

To summarize the MoD results for the 16 future periods, MoD pixels were grouped by change type and period. The proportion of each environmental variable was then calculated. The analysis focused on habitat expansion (gain) and habitat loss areas (Fig 6).

**Fig 6.**
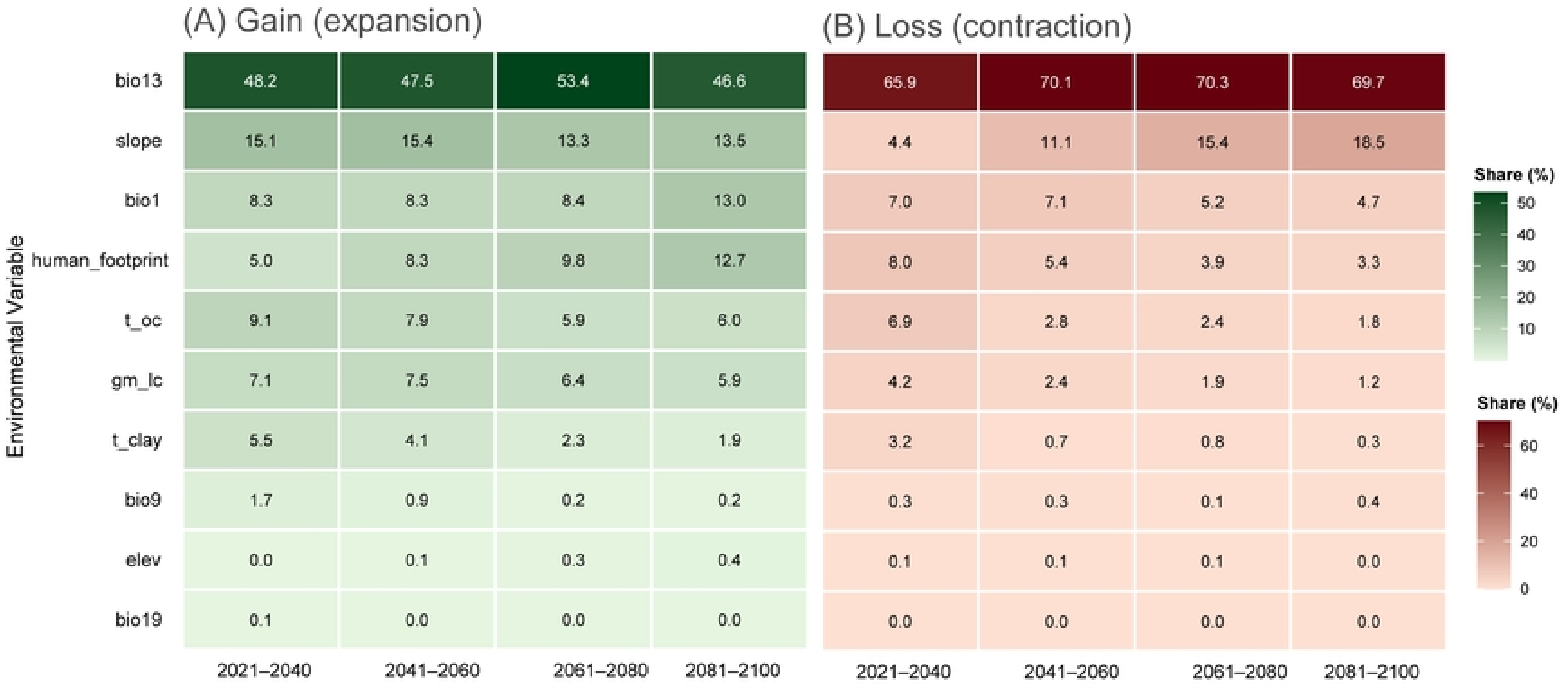
Dominant environmental variables (MoD) driving habitat expansion and loss of *R. chinensis* var. *spontanea*. (A) Gain. (B) Loss. Cell values show the proportion (%) of each variable among pixels of each change type in each period. Each period combines the four SSP scenarios.

The dominant environmental variables differed clearly between expansion and loss areas. In expansion areas, bio13 (precipitation of the wettest month) had the highest proportion in all periods (46.6%–53.4%). Slope ranked second (13.3%–15.4%). The proportion of human footprint increased from 5.0% in 2021–2040 to 12.7% in 2081–2100. In contrast, bio13 had a higher proportion in loss areas (65.9%–70.3%), peaking at 70.3% in 2061– 2080 and then declining slightly. Slope ranked second in loss areas, increasing from 4.4% to 18.5%. The proportion of human footprint decreased from 8.0% to 3.3%. These results indicate that precipitation of the wettest month was the variable most strongly associated with both habitat expansion and loss. Slope also became increasingly associated with habitat change, particularly habitat loss. The MoD composition of stable suitable and stable unsuitable areas is provided in Supporting information S17–S32 Figs.

MESS analysis showed that under future climate scenarios, environmental conditions across most of the study area remained within the range of the current reference climate (MESS ≥ 0). Areas with novel climatic conditions (MESS < 0) were scattered across the study area (Fig 7A, 7B). Under lower-emission scenarios, these areas occurred mainly in scattered patches. These areas expanded under higher-emission scenarios and became more concentrated in parts of the southern study area. The area with MESS < 0 increased over time under all four SSP scenarios, and scenario differences widened in later periods (Fig 7C). The largest increase occurred under SSP585, with an area of 301,331 km² by 2081–2100. The corresponding areas under SSP370 and SSP245 were approximately 157,000 km² and 73,000 km², while the area under SSP126 was only about 30,000 km². These results indicate that higher future emissions may lead to a larger area with climatic conditions outside the current reference range.

**Fig 7.**
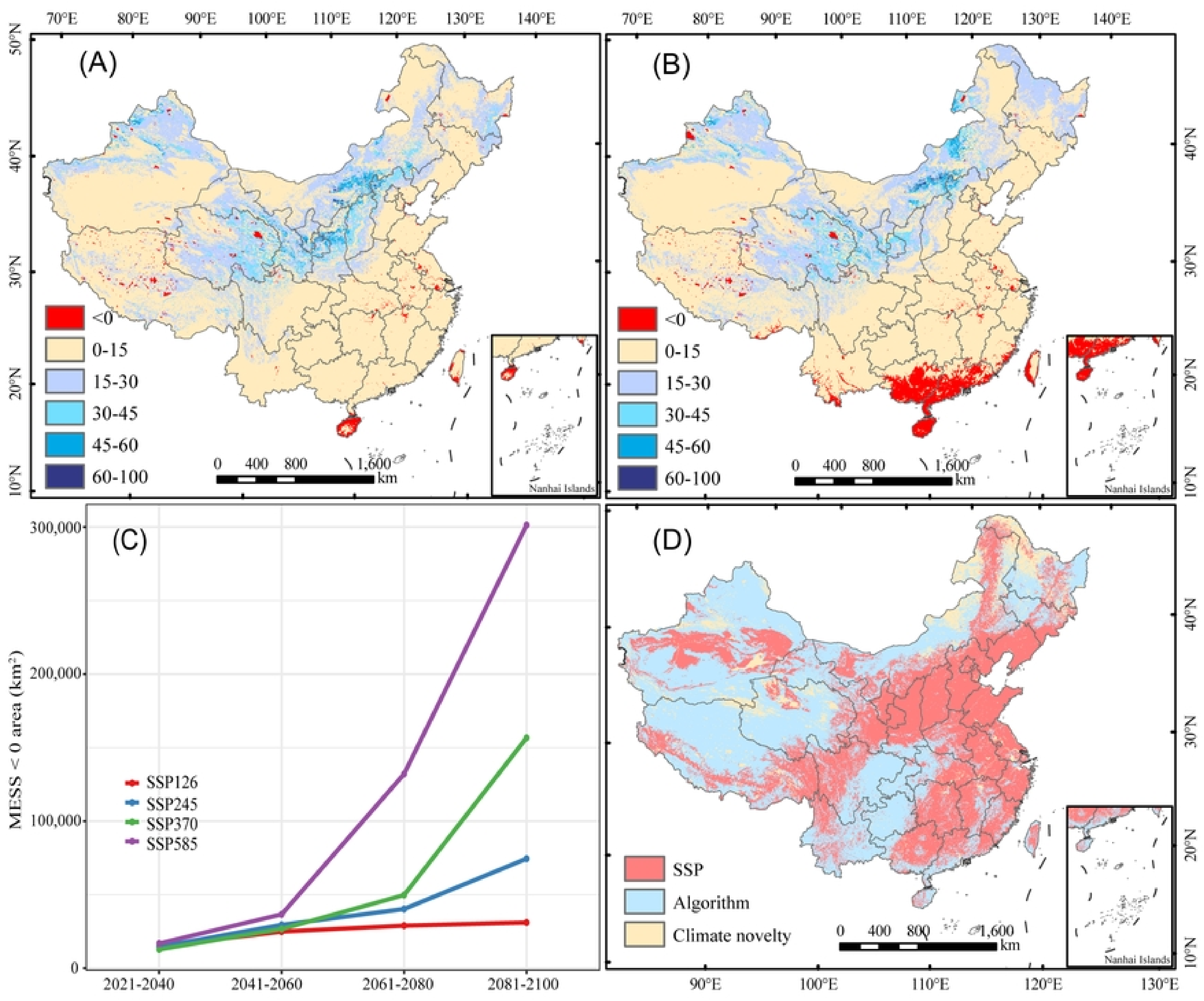
MESS-based extrapolation risk and main uncertainty sources. (A) MESS under SSP126 for 2081–2100. (B) MESS under SSP585 for 2081–2100. (C) Area with MESS < 0 under the four SSP scenarios. (D) Main uncertainty sources in distribution predictions (species distribution model algorithm, SSP emission scenario, and climate novelty).

Uncertainty partitioning showed that the SSP scenario was the main source of uncertainty in future distribution predictions for *R. chinensis* var. *spontanea* (Fig 7D). Spatially, uncertainty from SSPs was mainly distributed across large areas in the central, eastern, and southern parts of the study area. Uncertainty from algorithms occurred mainly in the western and some southwestern regions. Uncertainty from climate novelty was mainly located in parts of the northwestern and northern regions. A comparison of Fig 6 and Fig 7 showed that some habitat change areas dominated by bio13 and slope overlapped with areas of negative MESS values or high uncertainty. Predictions in areas with greater climate novelty or higher uncertainty should therefore be treated with caution. Extrapolation risk should also be considered when evaluating future habitat changes.

### 3.6. Integrated conservation planning

The spatial distributions of the 11 indicators are shown in S33 Fig. These indicators were then combined into the weighted scoring system (Table 3) to produce the composite conservation score. The composite score based on the 11 indicators varied spatially across the study area (Fig 8A). High-value areas were mainly concentrated in the transition zone between the Sichuan Basin margins and the Yunnan–Guizhou Plateau, indicating high conservation value. The study area was grouped into five conservation priority levels based on the quintiles of the composite score (Fig 8B). To identify priority conservation areas, we selected the top 5% of the study area by composite score and overlaid it with national nature reserves (Fig 8C). The top 5% area covered 479,992 km² and contained 97.33% of the core refugia. Core refugia made up 50.03% of this area. These results indicate that the top 5% by composite score can include most core refugia within a relatively small area. A sensitivity analysis with ±20% weight adjustment showed 99.46% overlap among the top 5% priority areas across different weight settings (Supplementary S1 Table), indicating that the priority areas are insensitive to weight specification and that the core area distribution is highly robust.

**Fig 8.**
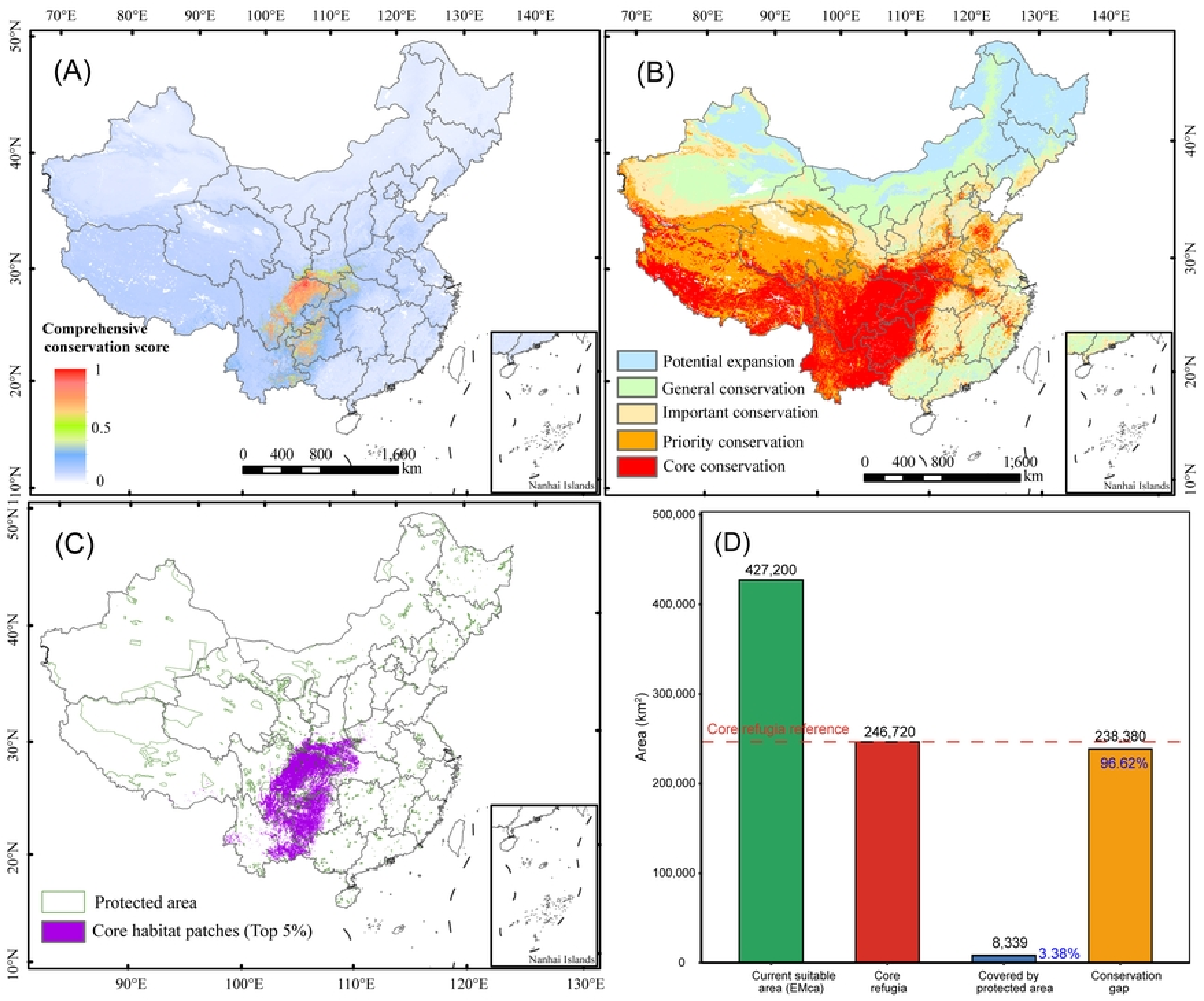
Composite conservation score, conservation priority levels, and conservation gaps for *R. chinensis* var. *spontanea*. (A) Continuous distribution of the composite conservation score. (B) Five conservation priority levels based on quintiles of the composite score. (C) Spatial overlay of the top 5% most urgent core areas and national nature reserves. (D) Bar chart of the areas of core refugia, existing nature reserve coverage, and conservation gaps.

### 3.7 Conservation gap analysis

We overlaid the top 5% most urgent core areas (479,992 km²) with national nature reserves (Fig 8C). The areas of these core areas, existing reserve coverage, and core refugia were then summarized (Fig 8D). National nature reserves covered only a small proportion of the core refugia for *R. chinensis* var. *spontanea*. Only 3.38% (8,339 km²) of the 246,720 km² of core refugia fell within national nature reserves. This indicates that national nature reserves provide insufficient protection for *R. chinensis* var. *spontanea*.

## 4 Discussion

Suitable habitat for *R. chinensis* var*. spontanea* is projected to change to varying degrees in the future. MoD analysis identified precipitation of the wettest month as an important driver of habitat change. This finding is consistent with Li et al. [5], who also reported precipitation as a key factor in niche differentiation. In addition, slope is also an important factor affecting habitat change. Therefore, under future climate conditions, changes in precipitation patterns and topographic features will directly affect the spatial shifts of habitat.

Suitable habitat is projected to expand under future scenarios (Fig 2A). Newly suitable areas are mainly located at high elevations and high latitudes, consistent with Tao et al. [2]. The centroid of suitable habitat shifted generally northeastward (Fig 2C), with the largest migration distance under SSP585.

Core refugia (246,720 km²) were mainly concentrated along the margins of the Sichuan Basin and the border zone of Chongqing, northern Guizhou, western Hubei, and southern Shaanxi (Fig 3). The complex topography of this region can maintain high climatic stability [31, 32]. MESS analysis showed that extrapolation risk areas (MESS < 0) occurred mainly in patches along the northwestern margin and the high-elevation transition zone (Fig 7A). Extrapolation risk areas and conservation priority areas were spatially separated. Conservation priority areas were therefore mainly delineated under climate-similar conditions and are relatively reliable. The multi-criteria framework performed well: the top 5% most urgent core areas covered 97.33% of core refugia. The size of the most urgent areas (the top percentage) can also be adjusted to meet different conservation needs.

Core refugia and high-scoring priority areas should be prioritized for protection. Given the large centroid migration under extreme scenarios and the climatic resistance to migration, ecological corridors or ex situ conservation should be considered. Such measures can reduce the loss of genetic resources. Because *R. chinensis* var. *spontanea* is closely related to *R. lucidissima*, the two should be managed as a species complex to reduce overall management costs.

## 5 Conclusions

This study developed an integrated framework for *R. chinensis* var. *spontanea* that combines ensemble modeling, refugia identification, risk assessment, priority area delineation, and conservation gap analysis. The EMca ensemble model performed best among the tested models. Precipitation of the wettest month and slope were important factors driving future habitat change. Current suitable habitat covers about 427,200 km². In the future climate scenarios, suitable habitat is projected to increase overall, with new areas shifting toward high latitudes and high elevations. Core refugia cover about 246,720 km² and are concentrated along the Sichuan Basin margins and the Yunnan–Guizhou Plateau transition zone. Under the 11-indicators framework, the top 5% most urgent core areas (479,992 km²) cover 97.33% of core refugia and remain robust to ±20% weight adjustment (spatial overlap > 99.46%). However, existing national nature reserves cover only 3.38% of core refugia, indicating a large conservation gap and an urgent need for stronger protection. This framework can also be applied to conservation planning for other rare and endangered plant species.

## Funding

This work was supported by the project “Genetic Diversity and Landscape Application of Wild Rosa Germplasm Resources in Chongqing” (grant XTZW2025-KF01).

## Competing Interests

The authors declare no conflict of interest.

## Author Contributions

Conceptualization: Lijiao Ai.

Data curation: Zhen Xing, Xueda Chen.

Formal analysis: Lusheng Wan.

Funding acquisition: Lijiao Ai.

Investigation: Zhen Xing, Fang Wang.

Methodology: Lusheng Wan.

Project administration: Lijiao Ai.

Software: Lusheng Wan.

Supervision: Lijiao Ai, Zhen Xing.

Validation: Zhen Xing, Lusheng Wan.

Visualization: Xinyue Chang, Zixuan Chen

Writing – original draft: Zhen Xing, Lusheng Wan.

Writing – review & editing: Lijiao Ai, Xinyue Chang.

## Data availability

All relevant data are within the paper and its Supporting information file.

## Supporting information

**S1 – S16 Figs. EMca–projected distribution maps and habitat change maps for the 16 future climate scenarios (4 periods × 4 SSPs).**

**S17 – S32 Figs. Dominant MoD variables for the current period and 16 future climate scenarios (4 periods × 4 SSPs).**

**S33 Fig. Spatial distribution of the 11 indicators used for conservation prioritization.**

**S1 Table. Results of the weight sensitivity analysis for the top 5% core areas.**

**S34 File. Full R–script for multi–criteria conservation–priority assessment.**

## Notes

### Competing Interest Statement

The authors have declared no competing interest.

